# Predicting context-dependent microbial responses to land-use change

**DOI:** 10.64898/2026.12.11.773284

**Authors:** B. Jones, T.I. Goodall, D.B. Fidler, J. Puissant, L. Jones, R.I. Griffiths

## Abstract

Despite abundant microbiome data, generalisable predictive frameworks remain lacking, hindering forecasts of microbial responses to complex disturbances such as land-use change. Here, using distributed data we model taxon responses to edaphic variables known to structure bacterial communities, and test whether these underpin change due to land-use. GAM models predicting dominant OTU relative abundances from pH and organic matter (SOM) alone performed comparably to complex models incorporating land-use and other environmental variables. Across independent local land-use contrasts, models captured variation in community dominance (*ρ* = 0.64) and beta-diversity (*r*_Mantel_ = 0.81) and recovered 61.2% of modelled indicator associations, 1.75 times that expected by chance. Nearly half of recurrent indicator taxa were associated with opposing management intensities across sites, yet much of this apparent inconsistency was predictable from the models. Whilst pH dominated, SOM improved model fit for nearly all modelled taxa in the training data. Gains in independent predictive performance were inconsistent, but SOM improved indicator recall particularly where management altered SOM with little change in pH. Its inclusion also enabled the identification of potentially SOM-responsive taxa in the independent data, notably among the actinomycetes. Lower indicator recall at experimental sites suggested additional responses to unmodelled drivers, potentially identifiable as departures from environmental expectations. Simple environmental models can enable the formulation of *a priori* hypotheses of microbiome change and support the development of context-aware microbial indicators. Since properties such as pH structure microbiomes across diverse ecosystems, this approach could extend beyond soils, providing a basis for identifying microbial responses both driven by and independent of prevailing environmental gradients.

## Introduction

Soils underpin many ecosystem processes associated with food production, carbon storage, nutrient cycling, and water regulation [1, 2]. Microorganisms play central roles in these processes [3, 4], and there is growing interest in incorporating microbial indicators into soil health assessment frameworks. More fundamentally, improved ecological understanding of microbial community responses is essential for predicting change in soil functionality under environmental and land-use pressures [5]. However, despite the proliferation of large scale soil microbiome surveys [6, 7], robust and generalisable microbial indicators of soil condition remain elusive. An unresolved challenge is to determine whether microbial responses to change are sufficiently predictable to enable transferable inference across soil types, regions and management regimes. Without such synthesis, microbiome observations remain difficult to interpret beyond individual study systems, limiting their utility for understanding, predicting and monitoring soil change across landscapes.

Human-induced land-use change represents the most pervasive contemporary perturbation of soil systems globally [8]. Transitions from semi-natural habitats to intensive food production consistently alter soil organic matter stocks, nutrient availability and pH with associated impacts on microbial community composition and functioning [9]. Numerous studies document microbial shifts associated with management [10, 11], yet we lack general predictions of how individual taxa respond across soil environmental contexts. Responses are often reported at coarse taxonomic resolution or using statistical representations that are difficult to interpret beyond individual studies. Furthermore, climatic history, parent material and pedogenesis generate substantial baseline variation in soil properties upon which land-use effects are superimposed, potentially leading to divergent microbial responses to similar management transitions. Land-use “intensity” is itself an anthropogenic concept, typically defined by aboveground management characteristics [12], and may not represent equivalent ecological pressures across soils. These complexities hinder the synthesis of microbial responses, the development of transferable indicators and, more generally, the formulation of testable ecological hypotheses in microbiome research.

The increasing availability of distributed molecular data, geospatial environmental resources and advanced modelling approaches offers opportunities to establish soil-specific expectations of microbial communities, against which observed departures can be quantified. However, across spatial scales, soil pH consistently outperforms other environmental predictors of microbial community structure, including climate, land use, topography and parent material [13–15]. Previous work has demonstrated that simple pH-based models can predict community composition across continental scales [16], and that modelling individual taxon responses to pH can predict variation in community structure and taxon relative abundances across national [17] and global scales [18]. Given that land-use intensification frequently alters soil pH [9], a substantial component of microbial responses to land-use change may therefore reflect predictable pH-mediated environmental filtering. However, this hypothesis remains largely untested across independent land-use contrasts. Moreover, microbial communities respond to multiple interacting environmental drivers, and it remains unresolved whether incorporating additional soil properties and other environmental variables improves predictive accuracy and transferability. Organic matter is of particular interest given the importance of microbial responses to organic matter dynamics for understanding soil carbon storage and biogeochemical feedbacks.

Whilst advances in microbial genomics increasingly permit functional characterisation of uncultured taxa, data-driven approaches are also needed to characterise ecological attributes. The diversity of soils, management practices and indeed microbial communities limits the utility of traditional narrative syntheses. Instead, predictive approaches are needed that integrate distributed molecular and environmental information to generate testable expectations of microbial responses at the taxon level. Here, we present a predictive modelling framework linking bacterial phylotype relative abundances (hereafter referred to as abundances) to soil pH and additional environmental variables. Using marker gene data from a national-scale survey spanning diverse habitats, we extend previous pH-based models [17] and evaluate predictive performance on independent data. Specifically, we ask: (i) whether simple models perform comparably to more complex environmental models; and (ii) whether models trained on distributed survey data can predict responsive taxa and their direction of change within independent, local land-use contrasts. We hypothesise that a substantial proportion of local land-use indicators can be predicted from management-associated changes in soil properties. Finally, we illustrate how departures from modelled environmental expectations could inform the identification of microbial responses to unmodelled drivers.

## Results and discussion

### Background to the modelling approach

We used bacterial 16S rRNA gene amplicon data from a large-scale survey of British soils [14, 17] to train taxon-level predictive models. The training dataset comprised 1003 samples across cropland, grassland, woodland and heathland habitats taken from the 2007 GB Countryside Survey (henceforth, “CS”). To contextualise our approach and demonstrate the central role of edaphic factors in shaping bacterial communities, we first conducted structural equation modelling (SEM) to quantify the strength of hypothesised pathways linking primary soil-forming factors to community diversity. In the SEM framework, climate, geology, and topography (slope) were specified as exogenous variables influencing land-use, which in turn affects soil properties and subsequently microbial communities. Direct paths from all predictors were also included. The results (Fig. 1A) confirm that soil pH exerts the strongest direct influence on bacterial diversity, consistent with prior studies [13, 14]. Direct effects of primary environmental variables on microbial diversity were generally weak or non-significant. Notably, within the British context, rainfall emerged as the strongest predictor of land-use, which in turn was strongly associated with both soil pH and organic matter. Although land-use retained a significant direct association with diversity, the strong interrelationships between land-use, pH and SOM suggest that these edaphic properties may capture substantial land-use-related variation in bacterial communities.

**Figure 1.**
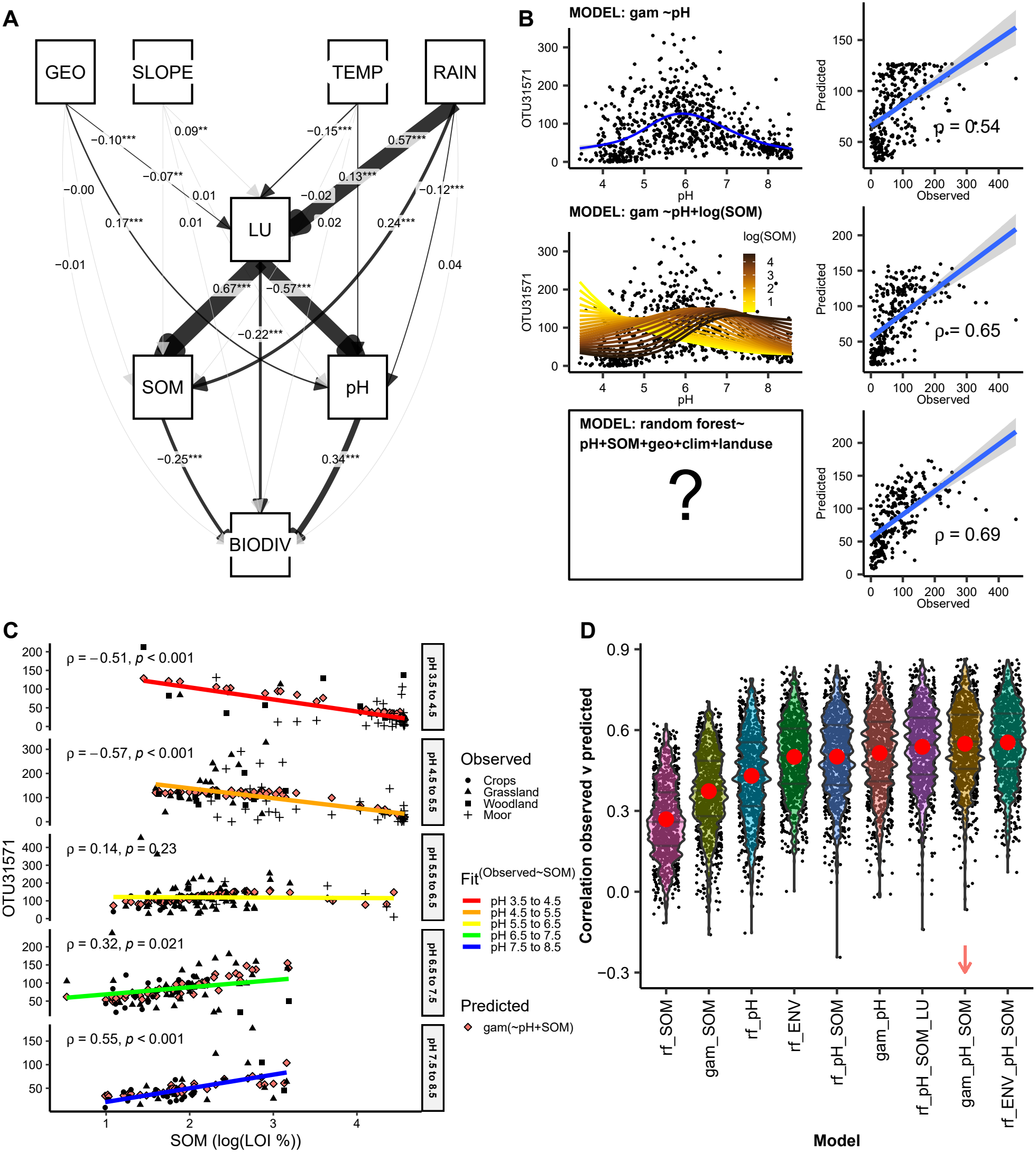
Contextualisation of the modelling approach on CS training data. (A) Structural equation model showing that climate, geology and topography influence bacterial communities primarily via land-use and soil properties, with soil pH exerting the strongest direct effect. (B) Example modelling of a dominant Bradyrhizobium OTU. GAMs show a unimodal pH response and improved predictions on a test data subset when including SOM, while Random Forest models offer little additional gain. (C) GAMs detect context-dependent responses to SOM in the test data: abundance declines with increasing SOM in acidic soils but increases under neutral conditions. (D) Model comparison across 1000 dominant OTUs shows that GAMs using pH and SOM perform as well in predicting OTU abundances in the test data as more complex models. All correlation coefficients (*ρ*) are Spearman rank correlations: observed vs predicted abundances (B, D) or observed abundances vs SOM (C).

We next assessed the importance of pH and soil organic matter, alongside broader environmental variables, in predicting phylotype abundances. To demonstrate, we focused on a single *Bradyrhizobium* OTU. *Bradyrhizobium* frequently ranks among the ten most abundant soil taxa, has previously been reported to respond to land-use [19], and has been proposed as an indicator of land-use intensity and SOM in calcareous soils [20]. Given the unimodal response of this OTU to pH [17], its abundance might be expected to either increase or decrease in response to management-associated increases in soil pH [9], depending on baseline pH. We examined whether incorporating SOM and additional environmental variables could improve predictions of its abundance. Using a 70:30 train:test split, we compared Generalised Additive Models (GAMs) incorporating pH alone or pH and SOM with Random Forest models incorporating additional environmental predictors (land-use, climate, topography and geology). Including SOM improved GAM predictive performance, which was comparable to that of the more complex Random Forest model (Fig. 1B).

The GAM fits further revealed that the relationship between abundance of the *Bradyrhizobium* OTU and SOM was dependent on pH (Fig. 1B), being negative in acidic soils but positive in more neutral soils. These contrasting relationships were captured in model predictions for the held-out test data (Fig. 1C), illustrating the potential for simple environmental models to predict context-dependent taxon–environment relationships. Extending the comparison to the 1000 most abundant OTUs, incorporating SOM improved GAM predictive performance for 85.5% of taxa (median paired increase in *ρ* = 0.025; paired Wilcoxon test, *p* < 0.001). Although the full Random Forest model performed significantly better than the pH–SOM GAM (*p* = 0.006), the additional predictive gain was marginal (median paired increase in *ρ* = 0.003), favouring the adoption of simpler, more readily interpretable GAMs (Fig. 1D).

### Final model specification and taxon selection

Prior to evaluating model performance on independent data, we opted to fit models only for selected taxa contributing substantially to multivariate community structure, thereby avoiding unstable fits associated with sparse or weakly structured taxa. Ecologically informative taxa were identified using unconstrained redundancy analysis (RDA) of Hellinger-transformed rarefied counts (5000 reads per sample). Species scores from the first four axes of the RDA were used to quantify each OTU’s contribution to the dominant gradients of community variation, and taxa were classified as strongly contributing if their absolute loading exceeded a threshold defined as the mean plus two standard deviations of the loading distribution on each axis. The first two RDA axes captured 21.5% and 10% of total community variation, respectively (combined 31.5%), with only a modest increase to 36.9% when including axes 3–4. Taxon selection based on RDA1–2 retained 1398 OTUs from the 33515 taxa present in the original dataset, while inclusion of axes 3–4 increased this to 1858. Given the relatively small gain in explained variance and focus on dominant community structure, subsequent analyses were restricted to taxa associated with the first two axes.

Negative binomial generalised additive models (GAMs) were fitted to the selected taxa using smooth functions of soil pH and organic matter (SOM), together with a tensor interaction between the two variables. For each OTU, additional models were fitted using pH alone, SOM alone, and additive pH + SOM terms, allowing model fit to be compared using AIC and explained deviance (Table 1). Across the 1398 successfully fitted taxa, SOM alone provided a better fit than pH alone for only 8.7% of taxa. Relative to the pH-only model, including SOM as an additive term (assuming a consistent SOM response across the pH gradient) improved model fit for 92.9% of taxa, increasing to 97.2% when an interaction term was included. Direct comparison of the additive and interaction models revealed that allowing the SOM response to vary with pH improved model fit for 70.7% of taxa. Given the known covariance between soil pH and organic matter [21, 22], the improved model fit demonstrates that adding organic matter captures additional variation beyond that explained by pH alone, but does not establish independent ecological effects. The context-dependent SOM associations illustrated in Fig. 1B therefore appear widespread among dominant bacterial taxa, with the relationship between SOM and taxon abundance varying according to soil pH. The full interaction model was most frequently supported (80.1% of taxa), explaining a median of 49% of deviance, and was therefore adopted for subsequent analyses.

**Table 1.** Relative importance of soil pH, soil organic matter (SOM) and their interaction in explaining bacterial taxon abundances. Model comparisons are based on 1398 OTUs successfully fitted using all four GAM formulations. The best-fitting model for each OTU was identified by the lowest AIC. Deviance explained is presented as median (interquartile range). Improved fit was defined as a reduction in AIC of at least two units. Additive contributions of SOM were assessed by comparing the additive model with the pH-only model, and interactive contributions by comparing the interaction model with the additive model. All comparisons are based on fits to the training data.

| Model | OTUs, n (%) | Deviance explained (%) | Better fit than pH alone, n (%) |
|---|---|---|---|
| **Best-fitting model** |  |  |  |
| pH alone | 17 (1.2%) | 41.6 (30.4–55.9) | – |
| SOM alone | 0 (0.0%) | 23.2 (17.1–31.6) | 121 (8.7%) |
| pH + SOM | 261 (18.7%) | 46.9 (36.2–60.4) | 1299 (92.9%) |
| **pH + SOM + interaction** | **1120 (80.1%)** | **49.0 (38.4–62.1)** | **1359 (97.2%)** |
| **Additional contributions of SOM** |  |  |  |
| Additive contribution only | 376 (26.9%) |  |  |
| Interaction with pH only | 65 (4.6%) |  |  |
| Both additive and interaction | 923 (66.0%) |  |  |
| Neither | 34 (2.4%) |  |  |

### Predicting taxon abundances and community structure in independent data

GAM performance was next evaluated using an independent, previously described dataset (U-GRASS project, henceforth “UG”; [9]) comprising paired contrasts of high- and low-intensity land management across experimental plots and managed agricultural fields in Britain (Table 2). Following one-to-one sequence-based matching of OTUs between datasets (≥97% sequence identity and ≥90% query coverage), abundances of 1238 matched taxa were predicted using the corresponding GAMs and independently measured soil pH and SOM.

**Table 2.**
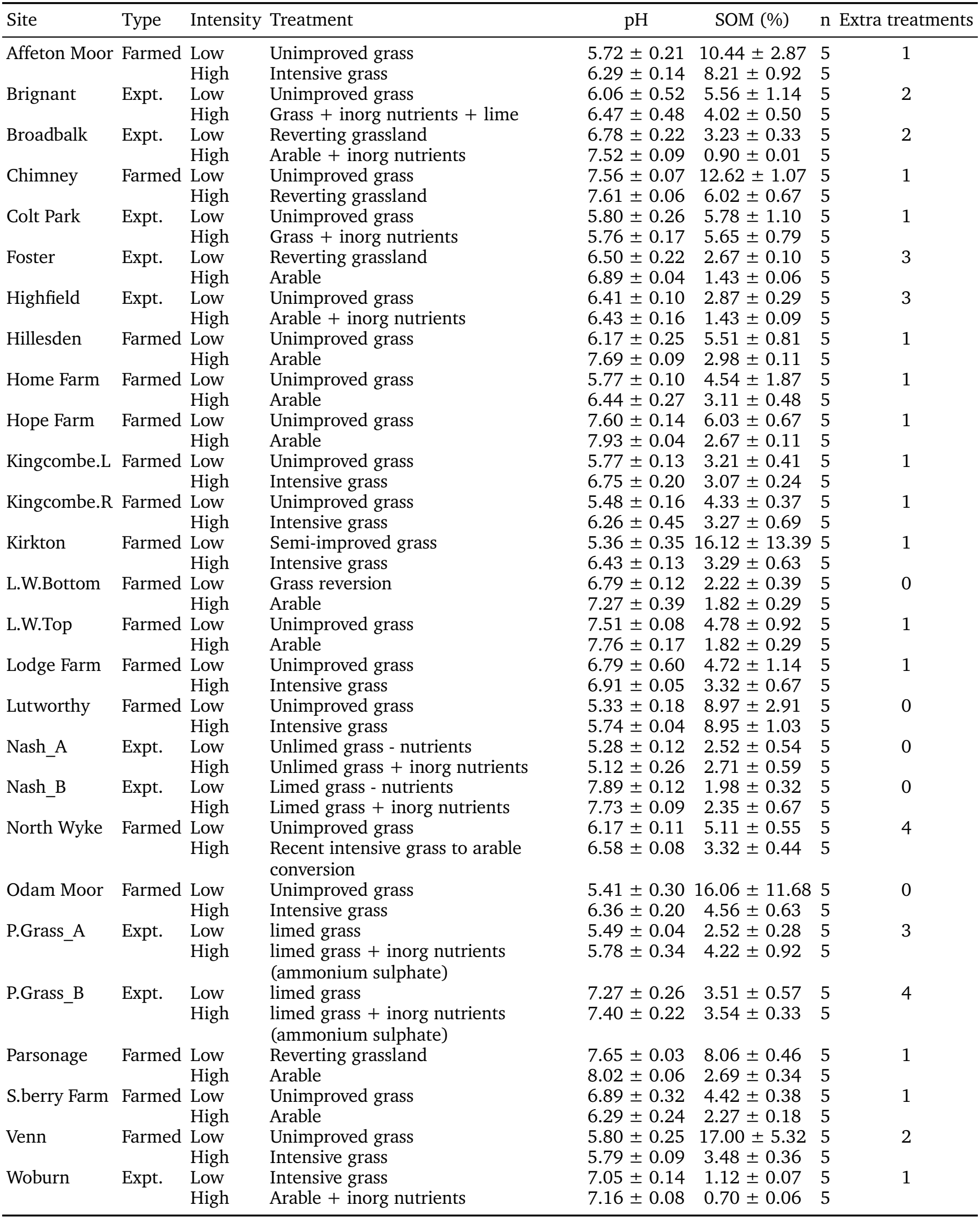
Site characteristics and management treatments in the independent validation dataset. Sites comprise experimental plots (Expt.) and managed agricultural fields (Farmed), with management intensity defined relative to the local treatment contrast. Soil pH and organic matter content (SOM, determined by loss on ignition) are presented as mean ± SD, with sample numbers (*n*) given for each treatment. The number of additional treatments sampled at each site is also indicated (Only included in Figures 2A and 2B).

Whilst incorporating SOM improved predictive correlations for 50.4% of taxa, median taxon-level abundance correlations were slightly lower than for pH-only models (*ρ* = 0.41 versus 0.43). Despite this, pairwise Bray–Curtis dissimilarities calculated from predicted and observed communities were highly correlated (*r*_Mantel_ = 0.81; Fig. 2A), with a marginal improvement over predictions based on soil pH alone (*r*_Mantel_ = 0.79). Predicted and observed community dominance, quantified as the cumulative relative abundance of the ten most abundant taxa per sample, showed moderate agreement (*ρ* = 0.64; Fig. 2B), again improving upon pH-only predictions (*ρ* = 0.56).

**Figure 2.**
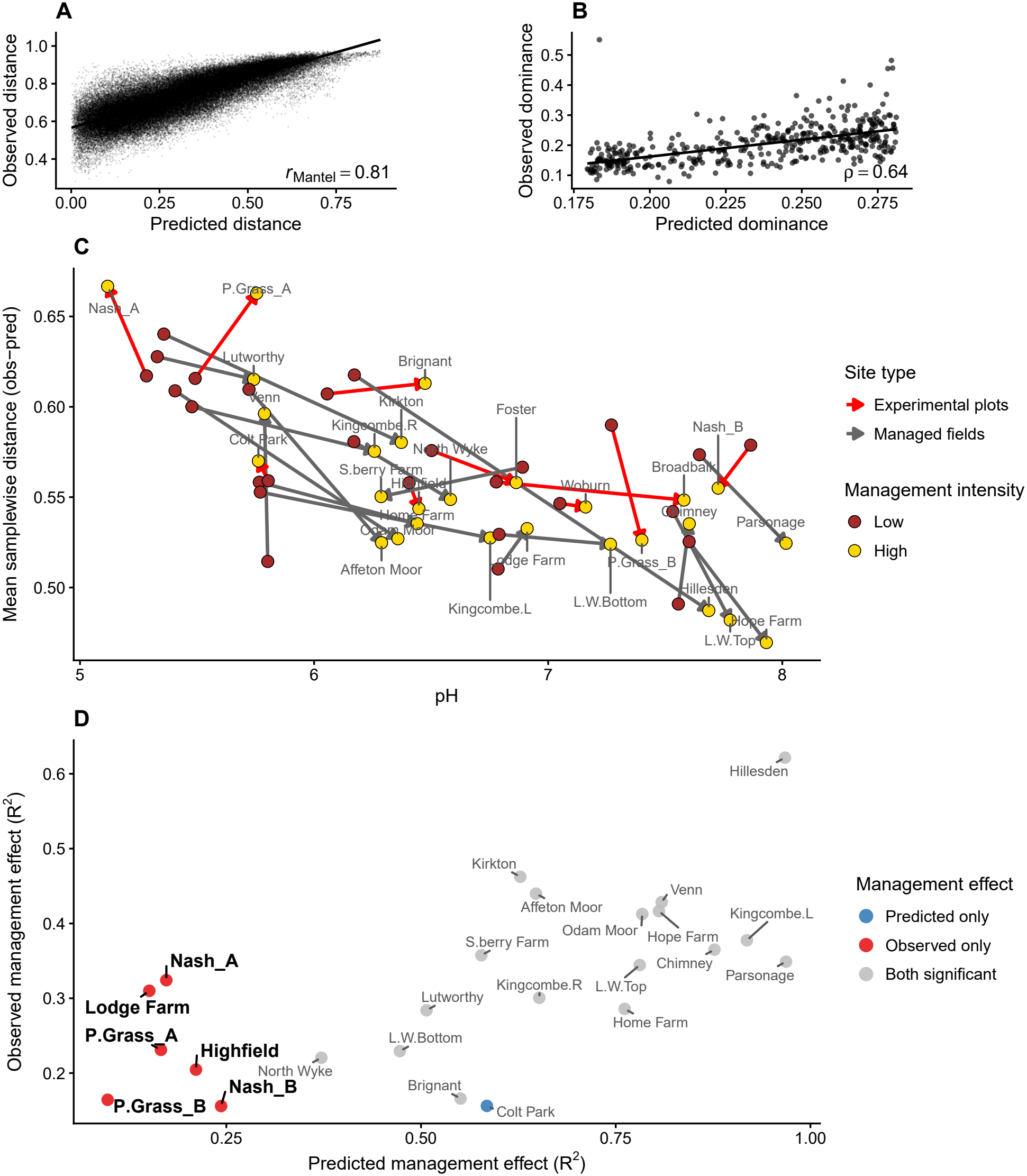
Independent validation of model predictions of bacterial community metrics. (A) Predicted versus observed pairwise Bray–Curtis dissimilarities between samples. (B) Predicted versus observed dominance (cumulative relative abundance of the top 10 taxa per sample). (C) Prediction error (Bray–Curtis dissimilarity between predicted and observed communities for each sample) summarised as mean values per site and management level, plotted against soil pH. Arrows indicate the direction and magnitude of management contrasts (low to high intensity) within each site, coloured by site type; points indicate management intensity. (D) Comparison of predicted and observed management effects (PERMANOVA R^2^) within sites. Points indicate whether effects were detected in predicted data, observed data, or both. Overall, predicted and observed patterns were broadly aligned, with discrepancies primarily in experimental systems.

Prediction error, calculated as the Bray-Curtis dissimilarity between predicted and observed communities for each sample (restricted to matched OTUs), varied systematically along the soil pH gradient. Across sites, mean prediction error was highest in more acidic soils and generally decreased towards neutral to alkaline conditions (Fig. 2C). This pattern may reflect greater compositional variability in acidic habitats [14] and was consistent across both experimental plots and managed agricultural fields, although responses to management intensification differed. Often in managed fields the increase in pH with intensification was associated with greater predictability of the intensive community. In experimental plots directions were more variable, with in some cases an apparent increase in unpredictability in intensified treatments (eg Nash_A, P.Grass_A).

To further evaluate whether the models captured management-driven community shifts, we compared the strength of management contrasts between predicted and observed communities using PERMANOVA within each site. In most cases predicted and observed management effects were broadly aligned (Fig. 2D). Predicted management effects were generally larger than observed effects, consistent with the absence of residual community variation in the model predictions. However, several sites exhibited significant management effects that were not predicted by the pH-organic matter models. These again were largely from experimental sites, indicating that additional environmental or management factors not captured by pH and SOM influence microbial community responses at these locations. For example, the Park Grass [23] and Nash’s Field [24] grassland experiments comprised long-term nitrogen additions to limed soils which served to minimise edaphic differences between management classes.

### Models can predict local indicators of land-use change

Following the evaluation of community-level predictions, we next assessed model performance at the taxonomic level by testing whether models could correctly predict indicator taxa of land-use intensification. Indicator species analysis [25] was applied independently to the observed and predicted community matrices within each site contrast, and model performance was evaluated based on the ability to recover observed indicators and correctly predict their direction of response.

Across managed field sites, models recalled a substantial proportion of observed indicators of both high- and low-intensity management (Fig. 3A). To determine whether this level of taxonomic recall exceeded that expected simply because many taxa were predicted as indicators, we compared the observed recovery with a site-stratified permutation null model. Across all site contrasts, considering only observed indicators for which models were available, observed recall (61.2%) was substantially greater than expected under random prediction (34.9%), representing a 1.75-fold enrichment over chance (permutation test, *p* = 0.001). Recovery of low-intensity indicators was particularly strong (67.5% recall; 1.86-fold enrichment), while high-intensity indicators were also recovered substantially better than expected (56.5% recall; 1.67-fold enrichment; both *p* = 0.001). Models based on pH alone also performed well, although inclusion of SOM modestly increased indicator recall (from 59.1% to 61.2%) and enrichment over chance (from 1.73- to 1.75-fold). Across sites, 43% of the variation in the change in recall obtained by including SOM was explained by the magnitudes of the pH and SOM contrasts between management intensities (multiple regression, *R*^2^ = 0.43, *p* = 0.003, *n* = 24). Gains in recall increased with the magnitude of relative changes in SOM (*β* = 17.9, *p* = 0.024) and decreased with the magnitude of pH change (*β* = −32, *p* = 0.002). Notably, at three sites where management substantially altered SOM but had little effect on pH (Chimney, Venn and Highfield), inclusion of SOM increased indicator recall from zero to 44–66%.

**Figure 3.**
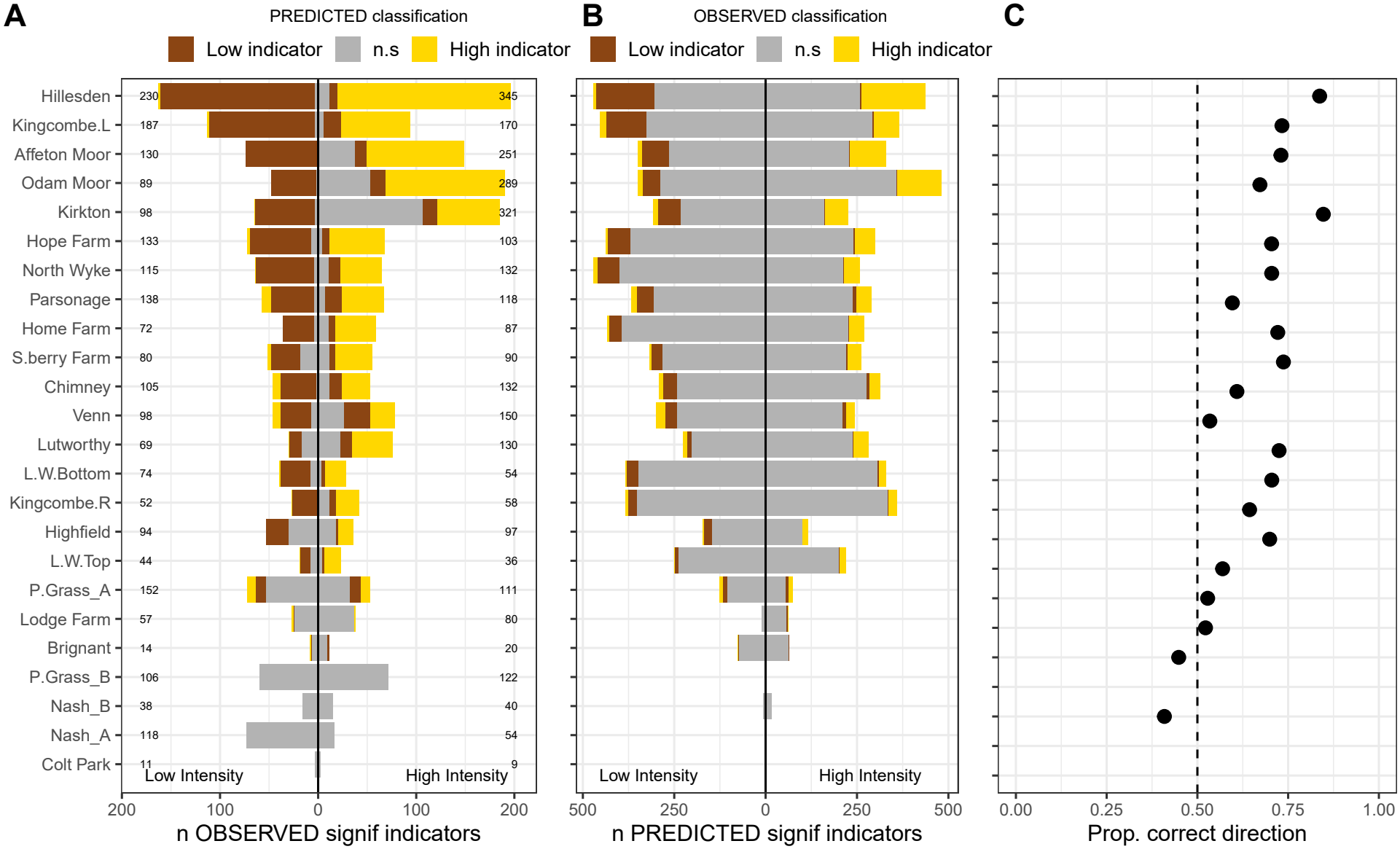
Taxon-level validation of predicted indicator responses to land-use change. (A) Recall of observed indicator taxa within each site. Bars show the number of observed low- (left) and high-intensity (right) indicators. Colours indicate predicted indicator classification (brown, low intensity; yellow, high intensity; grey, non-significant), whilst numbers denote the total number of observed indicators, including unmodelled taxa. (B) Precision of predicted indicator taxa. Bars show the number of taxa predicted as low- or high-intensity indicators within each site. Colours indicate whether these taxa were also observed as significant indicators (brown/yellow) or not significant (grey). (C) For taxa predicted as significant indicators but not observed as significant in field samples, points show the proportion of cases in which predicted and observed directions of change were concordant.

Consistent with the community-level analysis (Fig. 2D), predictive performance was reduced at experimental sites where management contrasts comprised only subtle edaphic differences. At these sites, the models predicted few indicators, suggesting that many observed responses were associated with management-related processes not captured by changes in soil pH or organic matter. This highlights the potential utility of the modelling approach in identifying responses to additional environmental drivers, which we return to later.

Despite relatively high recall, overall precision was low and differed little between models based on pH alone (16.3%) and those incorporating SOM (15.7%). However, incorrect predictions of opposing indicator classes were a minority. Instead, most prediction discrepancies arose because taxa predicted to respond significantly to land-use intensification were not detected as significant indicators in the observed data (Fig. 3B). This likely reflects additional local spatial variation in biotic or abiotic properties not captured by the pH–organic matter niche models, but may also partly arise from the absence of zero abundances in model predictions, resulting in maximal fidelity scores in the indicator species analysis. Importantly, taxa predicted to be indicators but not observed as significant generally changed in the predicted direction across most managed field sites (Fig. 3C), with overall directional concordance of 68.4%.

### The taxonomic features of observed and predicted land-use indicators

We next assessed whether the models could predict broader taxonomic patterns in indicator associations. At the phylum level, the composition of observed and predicted indicator assemblages largely reflected that of the underlying bacterial communities, with no major shifts in taxonomic representation apparent (Fig. 4A). Some differences between the CS and UG datasets may reflect the wider range of habitats represented in the CS, compared with the predominantly grassland and arable soils in the UG dataset. Although some shifts in the balance of low- and high-intensity indicators were evident across sites when ordered by pH (notably within the Acidobacteriota; Fig. 4B), most major phyla contained taxa associated with both management intensities.

**Figure 4.**
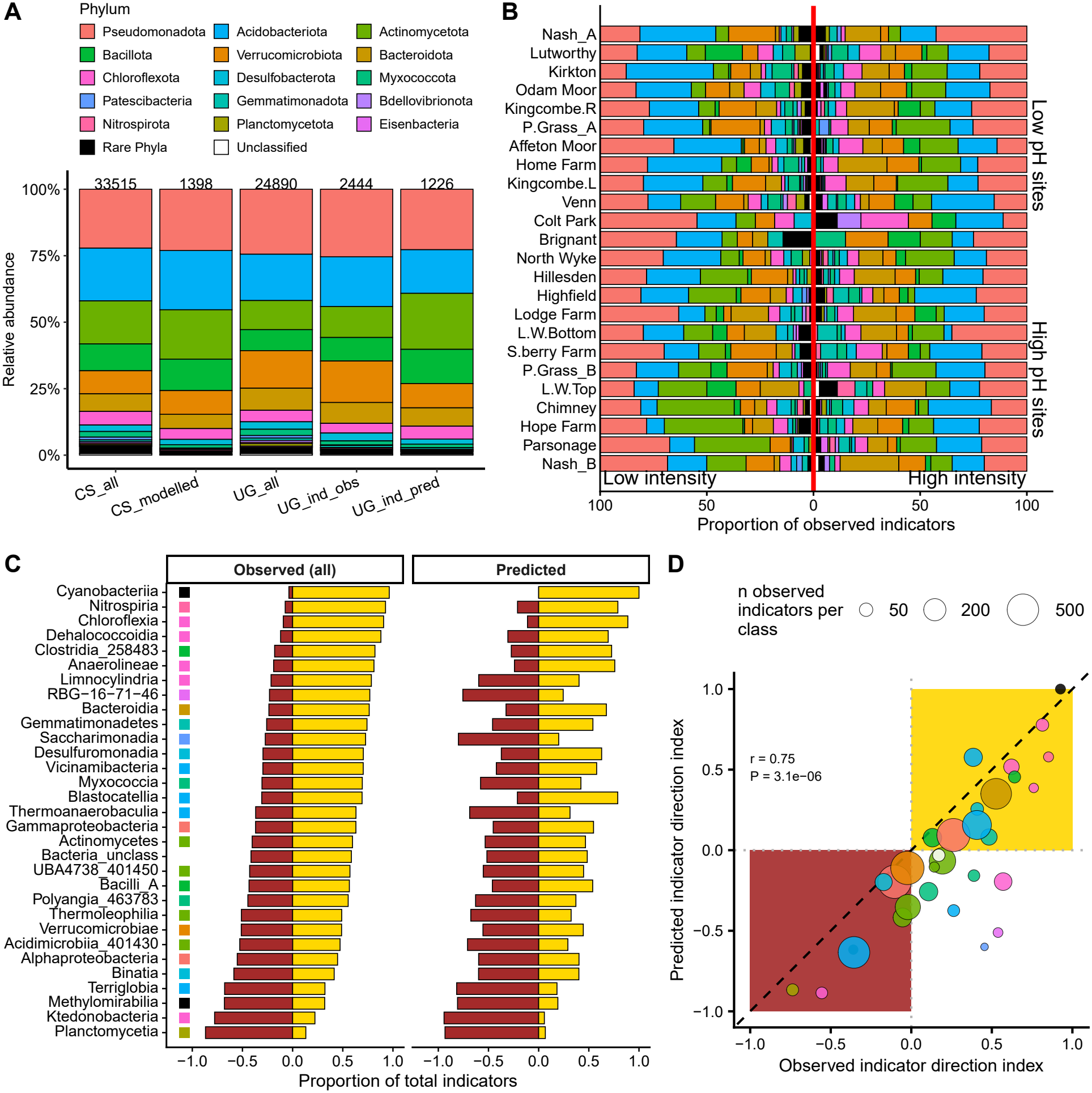
Taxonomic features of observed and predicted indicators. (A) Relative abundance of major bacterial phyla in the training (CS) and validation (UG) datasets. Bars show phylum level composition of all OTUs within each dataset (CS_all and UG_all); the subset of OTUs retained for modelling (CS_modelled); observed indicator taxa identified in the UG dataset (UG_ind_obs); and predicted indicator taxa (UG_ind_pred). Numbers above bars indicate the number of OTUs represented. (B) Phylum-level distribution of indicator taxa associated with low- and high-intensity management at each site, expressed as proportions of all indicator taxa within the management category. (C) Class-level proportions of indicator associations under low- (negative, brown) and high-intensity management (positive, yellow), for observed and predicted indicators. Results are shown for all observed indicators, and model-predicted indicators. Only classes with at least 20 observed indicator associations are displayed. (D) Spearman correlation between observed and predicted indicator direction indices across bacterial classes. Points are coloured by phylum and sized by the total number of observed indicator associations per class.

Clearer directional patterns emerged at the class level (Fig. 4C), with several classes predominantly associated with either low- or high-intensity management. Associations with high-intensity management were more prevalent among the classes examined, particularly within the Cyanobacteriia, Nitrospiria and Bacteroidia, alongside several classes within the Chloroflexota. Among classes associated with low-intensity management, Terriglobia (Acidobacteriota) was particularly well represented. These class-level associations were largely recovered by the models, with a positive correlation between observed and predicted indicator direction indices (*ρ* = 0.75, *p* < 0.001; Fig. 4D).

### Ecological characteristics of land-use indicators at the OTU level

A particular advantage of the modelling approach is that it permits prediction and evaluation of indicators at the phylotype level, avoiding the masking of contrasting ecological responses through taxonomic aggregation and facilitating more detailed ecological interpretation [26]. Considering all observed indicators in the test dataset, irrespective of whether they were modelled, 2444 distinct OTUs were identified as significant indicators, of which 47.7% were indicators at more than one site. The most widespread high-intensity indicator, a *Nitrosospira* OTU (Nitrosomonadaceae), was identified in 16 of the 24 sites (66.7%), whilst the most widespread low-intensity indicator, belonging to the genus Bog-257 (Koribacteraceae), occurred in 11 sites (45.8%).

Importantly, recurrence across sites did not necessarily imply consistency in the direction of association. Among OTUs identified as indicators in more than one site, 44.8% were associated with both high- and low-intensity management in different locations. However, this apparent inconsistency was frequently captured by the modelling approach. Observed and predicted indicator direction indices were positively correlated across OTUs identified as indicators at more than one site (*ρ* = 0.64, *p* < 0.001). Therefore, much of the apparent inconsistency in microbial indicator behaviour across sites may be explicable in terms of underlying environmental response functions.

To investigate the ecological basis of these responses, Figure 5 focuses on OTUs for which observed and predicted indicator designations were concordant in at least two sites, and observed and predicted abundances were well correlated (*ρ* > 0.5). A total of 263 taxa met these criteria, including both of the most widespread observed indicators identified above (Fig. 5, black ticks). For each OTU, the figure combines frequencies of correctly predicted indicator associations across contrasting site contexts (low or high pH sites) with fitted GAM responses to pH and organic matter, together with an assessment of whether predictable indicator behaviour within each site contrast was primarily attributable to differences in pH or organic matter.

**Figure 5.**
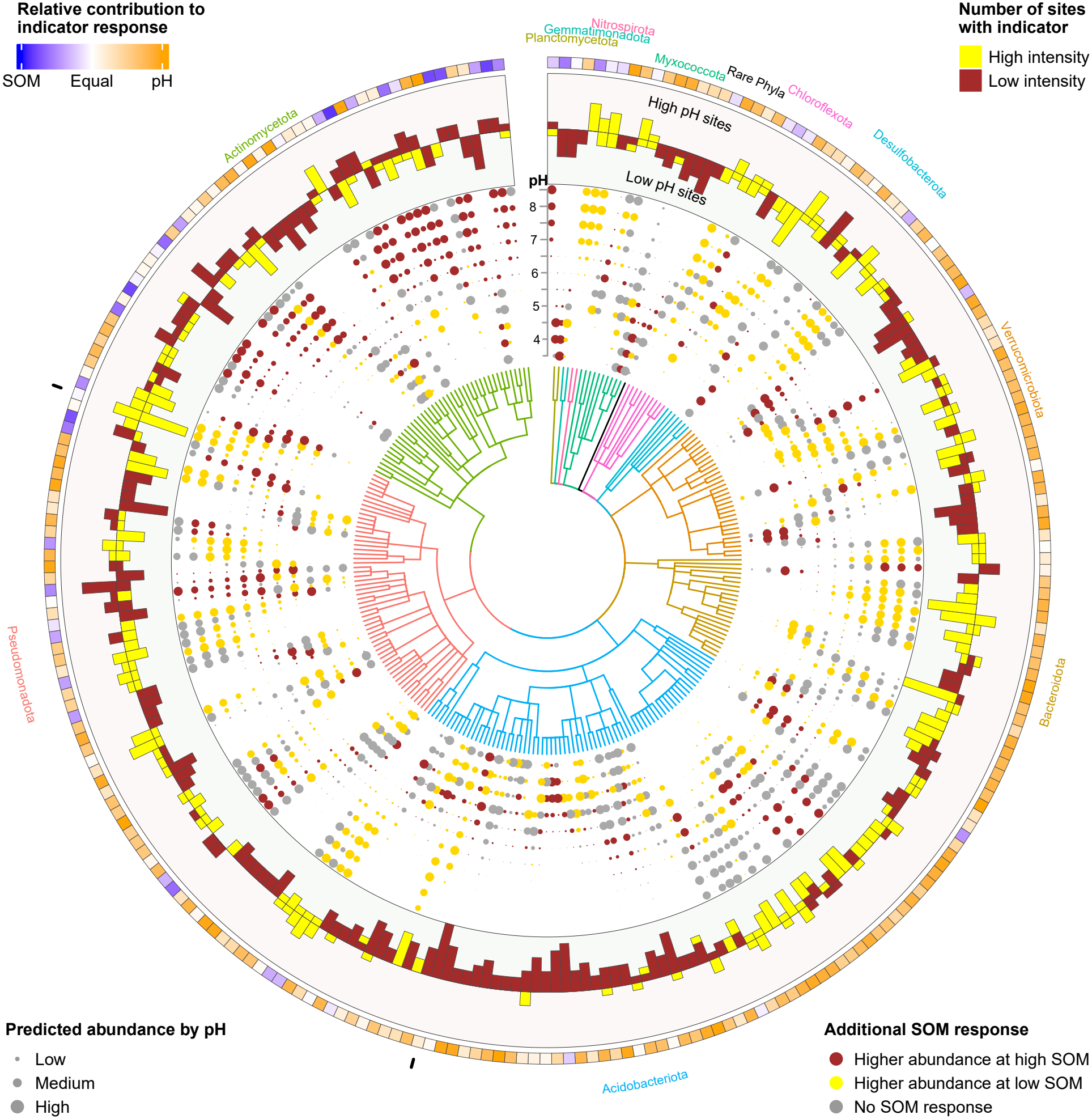
Soil pH and organic matter contributions to predictable indicators of land-use change. Only shown are OTUs for which indicator status and direction were correctly predicted at two or more sites, and for which observed and predicted abundances were correlated (*ρ* > 0.5). The central taxonomic dendrogram is coloured by phylum, and successive outward tracks show i) fitted abundance responses to pH and SOM; ii) the number of correctly predicted indicator associations at low- and high-pH sites; and iii) the relative contribution of pH and SOM to predicted indicator responses. Black radial ticks identify the most widespread observed high- and low-intensity indicators (*Nitrosospira*, Nitrosomonadaceae, and Bog-257, Koribacteraceae, respectively).

Among these predictably responsive taxa, pH generally dominated, although organic matter contributed substantially to predicted indicator responses for a subset of taxa. Consistent with the general increase in pH with intensification, low-intensity Acidobacteriota indicators typically exhibited acidic optima, whereas high-intensity indicators generally exhibited intermediate or neutral pH preferences. However, several Actinomycetota with intermediate or neutral pH optima also exhibited positive associations with organic matter and occurred as low-intensity indicators at high-pH sites. These taxa may therefore represent promising candidates for developing SOM-associated microbial indicators in less acid agricultural soils [20].

The most widespread high-intensity indicator, the *Nitrosospira* OTU identified above, was associated with high-intensity management at both low- and high-pH sites. Despite its preference for higher pH, the additional negative response to organic matter may contribute to its widespread indicator status across contrasting soil contexts. As a putative ammonia oxidiser [27], this OTU represents a functionally relevant microbial indicator whose response was both widespread and predictable from underlying environmental gradients.

### Detecting responses beyond those predicted by soil properties

While the models are effective at capturing land-use responses mediated by soil properties, these dominant signals are often not of primary interest. In both fundamental research and biomonitoring applications, the objective is more often to identify microbial responses to ecologically and societally important drivers such as nutrient amendments, vegetation change or pollution. We therefore explored whether an environmentally defined expectation could improve the interpretation of taxon-level responses to N enrichment. Figure 6 illustrates this concept for an exemplar OTU (genus Chryseolinea, phylum Bacteroidota), identified as the most abundant modelled High-intensity (ammonium addition) indicator at the limed Park Grass site. Importantly, its indicator status was not predicted by the environmental models, suggesting a potential specific response to long-term ammonium additions [23] not explained by soil pH and organic matter. Across the test U-GRASS dataset, the abundance of this taxon broadly followed the environmentally expected response derived from the independent CS training dataset, with notable positive deviations in the High-intensity treatment at the focal site (Fig. 6A).

**Figure 6.**
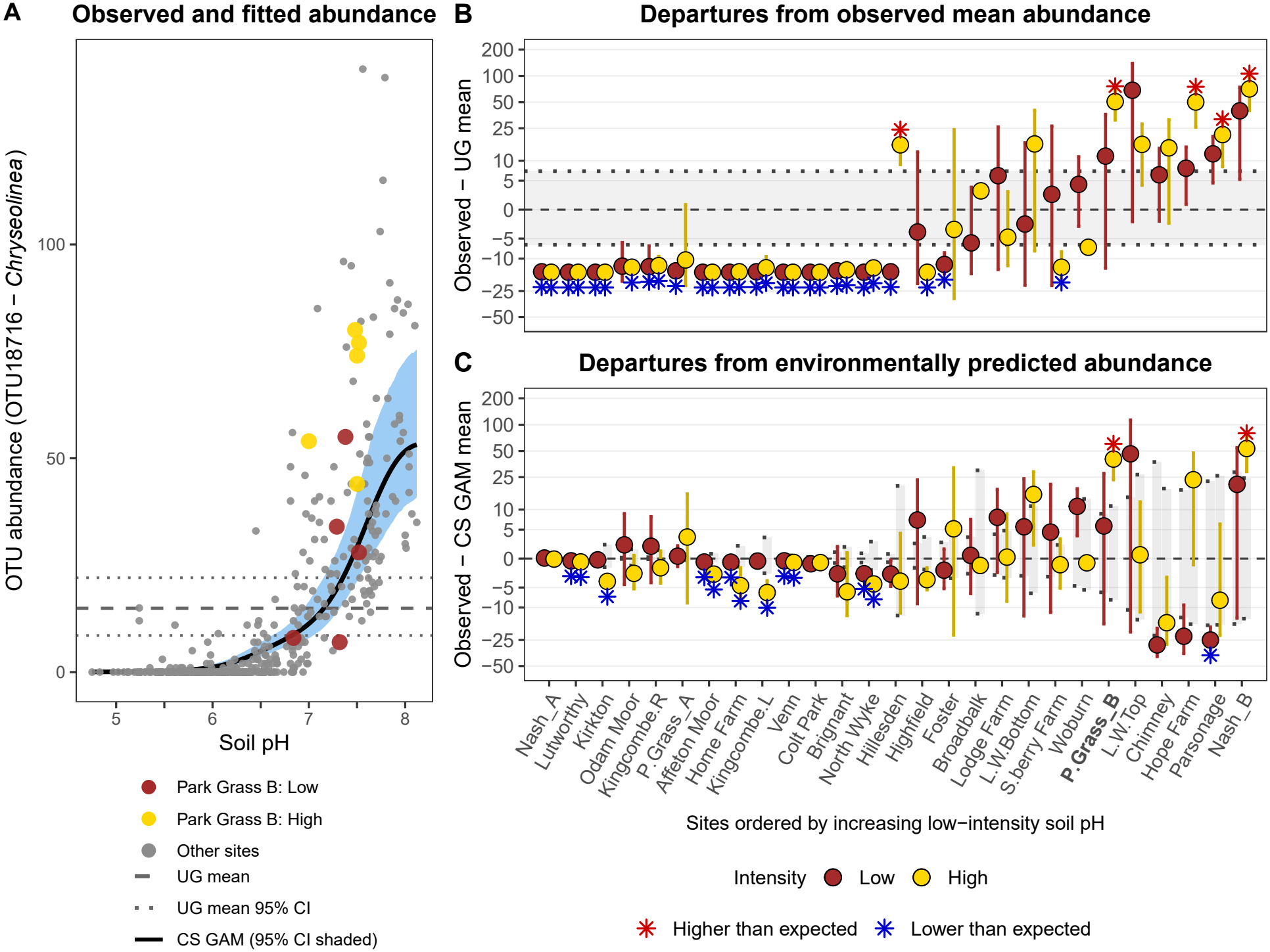
Detecting responses that deviate from environmental expectation. (A) Observed abundance of an exemplar OTU identified as a high-intensity indicator from Park Grass B, alongside GAM predictions from the training dataset (CS). The solid line represents mean predicted abundance across the soil pH gradient, averaged over the observed UG organic matter distribution, with shaded pointwise 95% confidence intervals. Dashed and dotted lines represent overall mean abundance in UG and its 95% confidence interval, respectively. (B, C) Mean deviations from overall abundance in the test dataset and CS GAM predictions, respectively. Error bars represent replicate-based 95% confidence intervals, whilst grey shading and dotted lines represent 95% confidence intervals around reference expectations. Red and blue asterisks identify positive and negative departures, respectively, based on non-overlapping 95% confidence intervals. Sites are ordered by mean pH under low-intensity management. Panels B and C use a common pseudo-logarithmic scale

If this taxon were proposed as a more widespread indicator of N enrichment, comparison against its overall mean abundance in the test dataset would identify several other high-intensity sites where it was substantially enriched (Fig. 6B). However, many sites would also be identified as having abundances below expectation, potentially leading to erroneous inference of low management intensity, since low abundances of this taxon are expected at low pH (Fig. 6A). Comparison against environmentally predicted means reduced the incidence of negative departures, whilst retaining evidence of enrichment at several sites, including another long-term lime and nitrogen addition experiment (Fig. 6C). This comparison also revealed negative departures at higher pH that were not detected when comparing against the overall mean.

This single-taxon example demonstrates the potential value of external, environmentally informed baselines for evaluating existing and identifying novel candidate microbial indicators. Wider application within ‘single sample’ biomonitoring frameworks would however, require thorough validation of many individual taxon models and their transferability to independent data, including their ability to accurately predict abundance magnitudes rather than just reproducing variation across paired samples. Further statistical development is also needed to establish generalisable measures of departure from environmental expectation, accounting for differences in abundance distributions and predictive uncertainty both between taxa and across environmental gradients. Importantly, our training and test datasets were generated using consistent DNA extraction, primer and PCR protocols, and further optimisation would be required for application across unstandardised methodologies [28].

The interpretation of departures also depends critically on the composition of the training dataset. Here, models were derived from UK soils spanning a range of habitats and management intensities, including intensively managed agricultural soils. Consequently, conformity to environmental expectation does not necessarily imply favourable ecological condition. Developing models from minimally impacted soils and extending their geographical coverage offers opportunities to establish more ecologically meaningful context-specific reference conditions [29] against which other microbial responses could be assessed.

## Conclusions

Microbial bioindicators are increasingly proposed as tools for assessing soil condition, yet our results demonstrate that indicator behaviour cannot be understood independently of environmental context. By modelling bacterial responses to pH and organic matter, we recovered a substantial proportion of local indicators of management intensity across independent land-use contrasts, without explicitly accounting for management itself.

Land-use intensification commonly alters soil pH and organic matter, but the magnitude and direction of these changes vary among management systems and landscapes. Consequently, the same taxon may occur as either a high- or low-intensity indicator depending on the environmental conditions being contrasted. Our analyses show that much of this context dependence is predictable from taxon-specific environmental response functions, helping to explain why universally applicable microbial indicators have proved elusive [30, 31]. Whilst pH was the dominant predictor, incorporating SOM improved model fit for nearly all taxa in the training data, but yielded more modest and context-dependent gains in predictive performance on independent data. The reasons for this remain unresolved, although it possibly indicates that measurements of soil pH may be more directly comparable across studies than those of SOM. Importantly, incorporating SOM improved indicator recall at sites where management altered SOM with little change in pH and revealed substantial contributions of SOM to predicted indicator responses among certain actinomycetes, highlighting the value of extending models beyond pH alone.

The ability of simple environmental models to capture substantial variation in microbial community structure and management responses does not imply that microbial communities are determined by only a small number of soil properties. Vegetation, management history, nutrient availability, soil structure and species interactions likely account for much of the unexplained variation. However, unlike categorical descriptors of land-use or management, pH and organic matter represent continuous, ecologically interpretable gradients that can be measured consistently across landscapes [26]. Future developments could incorporate experimentally derived response functions for additional drivers, with inorganic nutrient additions representing a promising target [32, 33].

This framework represents a shift from identifying indicators through within-dataset contrasts towards forecasting microbial responses. Predicting microbial communities from independently derived environmental response functions could enable departures from expectation to be quantified without requiring matched controls. As geospatial estimates of soil properties improve [34, 35], such models could generate spatially explicit microbiome baselines against which field observations could be assessed across scales. Whilst there remains scope to extend these models, achieving transferable microbiome predictions will require research efforts directed not only towards model development, but towards overcoming inconsistencies in molecular and soil analytical data across studies. With growing interest in biomonitoring and AI-driven approaches to microbiome prediction [36, 37], independently evaluated, interpretable models provide valuable benchmarks against which the predictive gains and transferability of more complex approaches can be assessed, whilst also facilitating ecological interpretation. More generally, given the importance of environmental gradients such as pH in structuring microbiomes across diverse ecosystems [38], this approach could extend beyond soils to predict environmentally structured responses and identify departures reflecting additional ecological drivers.

## Methods

### Datasets

The Countryside Survey (CS) dataset was used to train bacterial phylotype response models. CS is a nationally distributed soil monitoring programme across Britain, encompassing the majority of soil types, habitats, and land-use classes. Soils were sampled during the 2007 survey using a stratified random design based on 1 km squares selected from a 15 km grid, with stratification guided by the Institute of Terrestrial Ecology (ITE) land classification to ensure representation of major land-use classes. Within each square, up to five soil cores (15 cm depth, 5 cm diameter) were collected. A total of 1,113 soil samples were analysed by 16S rRNA gene amplicon sequencing. Full details of the sampling design, soil processing, and molecular methods are provided in [14] and [17]. Predictor variables included soil pH, soil organic matter (percent loss on ignition), climate (mean annual temperature and annual precipitation derived from WorldClim), topography (elevation and slope derived from the 90 m GB SRTM Digital Elevation Model), vegetation composition (Aggregate Vegetation Classification, [39]), and parent material (British Geological Survey 1 km Parent Material Model, European Soil Bureau definition).

The U-GRASS dataset was used as an independent land-use contrast dataset to evaluate model performance outside the model development framework. The U-GRASS study [9] was a UK-distributed soil survey encompassing local land-use transitions across working farms, nature reserves, and experimental sites, spanning a range of land-use intensities. At most sites, land-use contrasts represented low, intermediate, and high management intensity, and were typically constrained to within 200 m, minimising background variation in soil type and climate. Soil sampling was conducted between April and August 2015 using a paired sampling design in which semi-natural grasslands directly bordered arable or improved grassland sites. At each site, up to 5 cores were taken per land-use (15 cm depth, 5 cm diameter), with spatially paired replicates obtained where feasible. In total, 450 soil samples were collected across 33 sites. All samples were analysed using 16S rRNA gene amplicon sequencing using the same laboratory and informatic methodologies as the CS dataset.

### Amplicon sequencing

The same molecular approaches were used to characterise the communities in both test and training datasets. DNA was extracted from 0.3 g of soil using the MoBIO PowerSoil-htp 96 Well DNA Isolation kit (Carlsbad, CA) following manufacturer protocols. DNA libraries were prepared following a dual indexing strategy with 341F and 806R primers targeting the 16S V3-V4 region. Amplicons were synthesised using a high fidelity DNA polymerase (Q5 Taq, New England Biolabs) employing an initial denaturation of 30 s at 95°C, followed by 25 cycles of 30 s at 95°C, 30 s at 52°C and 2 min at 72°C. A final extension of 10 min at 72°C was then conducted to complete the reaction. Amplicon sizes were calculated using an Agilent 2200 TapeStation system and libraries were normalized with SequalPrep Normalization Plate Kit (Thermo Fisher Scientific). Library concentrations were quantified using a SYBR green quantitative PCR (qPCR) assay with primers specific to the Illumina adapters (Kappa, Anachem). Sequencing was conducted on the Illumina MiSeq with V3 chemistry producing 2 x 300 bp reads. Forward and reverse sequencing reads were joined with PEAR (sco.h-its.org/exelixis/web/software/pear), sequences were then quality filtered with FASTX tools (hannonlab.cshl.edu), chimeric sequences were then removed with VSEARCH_UCHIME_REF. Sequences were clustered into OTUs with VSEARCH_CLUSTER based on 97% sequence similarity (github.com/torognes/vsearch). Representative OTU sequences from both datasets were assigned updated taxonomy using the naïve Bayesian classifier implemented in the DADA2 R package, with Greengenes2 (release 2024.09) as the reference database.

### Statistics and other analytics

#### Model development using the Countryside Survey dataset

All modelling was conducted using 16S rRNA gene data from the Countryside Survey (CS) 2007 dataset. Samples with fewer than 5,000 sequencing reads were removed prior to analysis. Community outliers were identified using Bray-Curtis dissimilarities and removed prior to downstream analyses. Samples were then rarefied to 5,000 sequencing reads. To focus modelling on taxa contributing most strongly to community-level variation, OTUs were first screened using unconstrained ordination of Hellinger-transformed community data. OTUs contributing disproportionately to variation along the first two ordination axes (absolute loading > mean absolute loading + 2 SD) were retained for modelling.

Generalised additive models (GAMs) were fitted for each selected OTU using the mgcv package in R [40]. Rarefied OTU read counts were modelled as the response variable, with soil pH and organic matter (percent loss-on-ignition) included as smooth predictor terms. A tensor-product smooth was used to model interactions between pH and SOM. Models were fitted using a negative binomial error distribution to account for overdispersion, with smoothing parameters estimated using restricted maximum likelihood (REML). OTUs occurring in fewer than ten samples were excluded from model fitting. For each OTU, a series of nested GAMs was fitted, including pH-only, SOM-only, additive pH+SOM, and pH+SOM interaction models, allowing the relative contributions of the two environmental gradients to be quantified. SOM was modelled without transformation throughout, except for the illustrative GAM response curves for the Bradyrhizobium OTU (Fig 1B), which were fitted using log-transformed SOM.

To benchmark GAM performance against alternative modelling approaches, random forest (RF) models were also fitted using the randomForest package in R. RF models were trained using pH alone, SOM alone, pH+SOM, pH+SOM+land-use class, the full environmental dataset, and the full environmental dataset excluding pH and SOM. Additional environmental predictors comprised WorldClim-derived climate variables, Aggregate Vegetation Classification, elevation, slope, BGS parent material classification, soil C and N contents, moisture content and Olsen P. RFs were used as a non-parametric comparator to evaluate whether flexible machine-learning models substantially outperformed the GAM-based approach. Initial model evaluation for both GAMs and RFs was conducted using a random split of the CS dataset, with 70% of samples used for training and 30% retained for testing. Model performance was assessed using Spearman rank correlation, coefficient of determination (R²), and root mean squared error (RMSE) between observed and predicted abundances. Differences in predictive performance between selected model formulations were assessed using paired Wilcoxon signed-rank tests of OTU-specific Spearman correlations. Given their comparable predictive performance and greater interpretability, GAMs were selected and refitted using the full CS dataset to maximise statistical power. These final GAMs were subsequently evaluated using an independent validation dataset (U-GRASS).

#### Model validation using the U-GRASS dataset

For the U-GRASS dataset, samples with fewer than 5,000 sequencing reads were removed and the remaining samples were rarefied to 5,000 reads per sample. Representative sequences of modelled CS OTUs were matched to U-GRASS OTUs using VSEARCH global alignment with a minimum sequence identity threshold of 97% and a minimum query coverage of 90%. Where multiple candidate matches occurred, one-to-one mappings between CS and U-GRASS OTUs were established by retaining the highest-identity alignments and resolving ties using alignment length, mismatch frequency and OTU abundance rank. Predicted abundances for matched U-GRASS OTUs were generated by applying the fitted CS GAMs to measured soil pH and organic matter variables. Predicted abundances were retained as continuous expected read counts, without rounding or simulation of residual count variation.

Model performance was evaluated at multiple levels. Taxon-level predictive performance was assessed using Spearman correlations between observed and predicted abundances across samples. Community dissimilarity among samples was calculated from both observed and predicted OTU abundance tables using Bray-Curtis distances. Agreement between observed and predicted community structure was assessed using pairwise distance correlations and Mantel tests. Given that predictions were restricted to a subset of taxa, we assessed variation in community dominance rather than overall alpha diversity. Dominance was quantified as the cumulative relative abundance of the ten most abundant OTUs within each sample, calculated independently for the full observed and modelled communities. Correspondence in dominance across samples was assessed using Spearman rank correlations.

Site-level analyses of management responses were restricted to contrasts with at least four replicates per management intensity (24 contrasts). To evaluate the ability of the models to recover community-level management effects, separate PERMANOVAs (adonis2; 999 permutations) were conducted on observed and predicted OTU tables within each site, with management intensity as the explanatory variable. The resulting *R*^2^ values were compared between observed and predicted communities.

For comparisons of community structure and dominance, predictions based on modelled OTUs were evaluated against metrics calculated from the full observed community. For sample-level comparisons of observed and predicted community composition, analyses were restricted to matched OTUs.

#### Indicator species validation

Indicator taxa associated with management intensity were identified independently from observed and predicted OTU abundance tables using Dufrêne–Legendre indicator species analysis, implemented in the labdsv R package. Indicator classifications were assigned as high-intensity indicators, low-intensity indicators or non-significant taxa based on nominal significance (*p* < 0.05) and the direction of differences in mean abundance between treatments.

Recall was calculated as the proportion of observed indicator associations among modelled taxa that were correctly predicted, whilst precision was calculated as the proportion of predicted indicator associations that were correctly recovered in the observed data. Both metrics required agreement in indicator direction. The additional predictive value of SOM was assessed by comparison with pH-only models. Differences in site-level directional recall (percentage points) were related to absolute differences in mean pH and absolute log ratios of mean SOM between management intensities using multiple linear regression.

To determine whether recovery of observed indicator taxa exceeded that expected by chance, we performed a site-stratified permutation test. Predicted indicator classifications were randomly reassigned among modelled taxa within each site, preserving the number of taxa in each prediction class whilst holding observed classifications constant. This randomisation was repeated 999 times to generate null distributions of indicator recovery within and across sites. Recovery of low- and high-intensity indicators was also evaluated separately.

To quantify the balance of associations with high- and low-intensity management across sites, we calculated an indicator direction index:

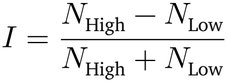

where *N*_High_ and *N*_Low_ are the numbers of high- and low-intensity indicator associations across sites. The index ranges from −1 (exclusively low-intensity indicators) to +1 (exclusively high-intensity indicators), with intermediate values reflecting associations with both management intensities. Indices were calculated independently for observed and predicted indicators at both taxonomic class and individual OTU levels, and compared using Spearman rank correlations. Class-level analyses were restricted to classes with at least 20 observed indicator associations, and OTU-level analyses to taxa identified as observed indicators in at least two sites.

#### Characterising fitted responses to pH and organic matter

To visualise the environmental response functions of selected indicator OTUs, fitted GAMs were used to generate predicted abundances across environmentally realistic combinations of pH and organic matter represented in the Countryside Survey dataset. Soil pH was divided into 0.5-unit bins, retaining bins containing at least ten samples. Within each bin, representative low, medium and high organic-matter conditions were defined as the median of the lowest 20%, all, and highest 20% of observed loss-on-ignition values, respectively. Predictions were generated at the midpoint of each pH bin for these three organic-matter conditions.

#### Quantifying the contributions of pH and organic matter to predicted indicator responses

To quantify the relative contributions of pH and organic matter to predicted indicator responses, we used a site-specific counterfactual analysis, restricted for each OTU to sites at which its indicator classification was correctly predicted.

Mean pH and organic matter were calculated separately for the high- and low-intensity treatments at each site. Fitted GAMs were then used to predict OTU abundances under all four combinations of these treatment-level environmental conditions. The contributions of pH and organic matter were calculated using a two-variable Shapley decomposition, averaging the predicted effect of changing each variable across both treatment levels of the other:

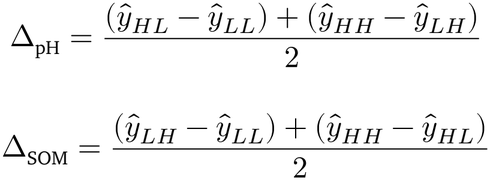

where the first and second subscripts denote the management intensity (H or L) from which pH and organic matter values were derived, respectively. This symmetric decomposition partitions the total predicted abundance difference between pH and organic matter, sharing joint effects equally between the two variables.

For each OTU, absolute contributions were averaged across sites, and their relative importance was expressed as:

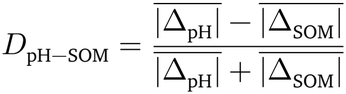

Values range from −1 (entirely organic-matter-associated responses) to +1 (entirely pH-associated responses), with zero indicating equal contributions.

#### Detecting deviations from environmental expectation

To illustrate the potential application of environmentally informed reference abundances, we examined departures from expectation for a selected high-intensity indicator OTU at the limed Park Grass site. Observed abundances across the U-GRASS dataset were compared against two reference expectations: the overall mean abundance within U-GRASS and environmentally predicted abundances derived from the independent CS GAM.

Confidence intervals around the overall mean were estimated by bootstrapping across sites (4,999 iterations). Uncertainty in GAM-predicted mean abundances was quantified using 2,000 simulations from the multivariate normal distribution of fitted model coefficients, incorporating smoothing parameter uncertainty. For visualisation of the fitted pH response, predicted abundances were averaged over the observed U-GRASS organic-matter distribution.

Departures from reference expectations were calculated for individual samples and summarised by site and management intensity, with replicate-based 95% confidence intervals. Positive and negative departures were highlighted where confidence intervals around observed mean departures did not overlap those around the reference expectation. These comparisons were intended to illustrate the approach rather than provide formal statistical tests of departure.

#### Other routines

Structural equation modelling (SEM) was used in an exploratory manner to illustrate broad relationships among environmental drivers and bacterial diversity within the Countryside Survey dataset. Bacterial diversity was quantified using Shannon diversity calculated from rarefied OTU tables. Structural equation models were fitted using the lavaan package in R and used primarily to provide a conceptual overview of direct and indirect environmental controls on bacterial diversity. Additional predictors included the numeric Aggregate Vegetation Classification code (associated with soil nutrient availability, [39]); an ordinal index representing the expected influence of geological substrate on soil acidity derived from the parent material classes, and WorldClim derived temperature and precipitation variables.

## Acknowledgements

This work was supported by the European Union through the Horizon Europe projects BioMonitor4CAP (Grant Agreement No. 101081964), AI4SoilHealth (Grant Agreement No. 101086179), and by the Horizon 2020 project SOILGUARD (Grant Agreement No. 101000371). The Countryside Survey data were collected through the UK Centre for Ecology & Hydrology’s long-term Countryside Survey, supported through the Natural Environment Research Council National Capability programme. The land-use contrast datasets were generated as part of the Natural Environment Research Council (NERC) Soil Security Programme project U-GRASS: Understanding and Enhancing Soil Ecosystem Services and Resilience in UK Grass and Croplands (Grant No. NE/M017125/1).

The authors gratefully acknowledge the contributions of all project partners involved in the development, collection and curation of the soil biodiversity, environmental and land-use datasets; and particularly to Hyun Soon Gweon for initial bioinformatic processing. We also thank the landowners, farmers and site managers who facilitated access to the U-GRASS sampling sites, including Rothamsted Research, Aberystwyth University, the James Hutton Institute, Scotland’s Rural College, Myerscough College, Natural England, Earth Trust, the RSPB, Dorset Wildlife Trust and Berks, Bucks & Oxon Wildlife Trust, together with the other participating Wildlife Trusts and agricultural partners.

## Data and code availability

Raw amplicon sequencing data for the Countryside Survey and U-GRASS datasets are available through the European Nucleotide Archive (ENA) at EMBL-EBI under the previously reported accession numbers PRJEB45286 and PRJEB36119, respectively. The corresponding OTU abundance tables, taxonomic assignments and unrestricted metadata used in this study have been deposited in Zenodo (https://doi.org/10.5281/zenodo.25091894). Environmental metadata for the Countryside Survey, including soil pH and organic matter, are publicly available under licence through the Environmental Information Data Centre (EIDC) at https://catalogue.ceh.ac.uk/documents/79669141-cde5-49f0-b24d-f3c6a1a52db8. Additional Countryside Survey metadata used in the analyses presented in Figure 1, including habitat classifications and geospatially derived environmental variables, are held by the UK Centre for Ecology & Hydrology and are not publicly available to protect the confidentiality of sampling locations. All code used for data processing, statistical analyses, figure production and manuscript generation is available at https://github.com/robiwangriff/soil-microbe-pred.

## Author Contributions

The study was conceived by BJ and RG, who developed the analytical code and drafted the manuscript, using molecular data generated by TG. Collection of the U-GRASS data was coordinated by JP. All authors contributed to the writing and revision of the manuscript.

